# Diurnal variation in neonatal endotoxemic mortality and the effects of early-life circadian disruption

**DOI:** 10.64898/2026.12.23.776369

**Authors:** Devashis Mukherjee, Sarah Cioffi, Katherine Wen, Asha Thomas, Sylvia Kertesy, Chinyere Iweka, Peter MacFarlane, Lalitha Nayak

**Author notes:** Corresponding author: Devashis Mukherjee, Division of Neonatology, UH Rainbow Babies and Children’s Hospital, 11100 Euclid Ave, Cleveland, OH 44106. Category: Basic Science.

## Abstract

**Background:** Preterm neonates experience high mortality from sepsis and are housed in neonatal intensive care units (NICU) that disrupt diurnal light cues during a critical period of immune development. Whether neonatal immune responses to bacterial endotoxin vary by time of day, and how postnatal circadian disruption affects neonatal endotoxemic mortality, are unknown.

**Methods:** C57BL/6 pups were challenged with lipopolysaccharide (LPS) on postnatal day 4 (P4) at four Zeitgeber times to assess diurnal variation. Separately, litters were randomized from birth to a 12:12 light:dark cycle (LD) or constant light (LL) through P4, followed by LPS challenge. Mortality, peripheral and splenic immune phenotyping, serum cytokines, splenic clock gene expression, and antibody-mediated neutrophil depletion were analyzed.

**Results:** P4 pups exhibited diurnal variation in LPS mortality, phase-shifted from the adult rhythm. LL exposure produced a five-fold increase in 48-h mortality versus LD (P=0.006), persisting after daily maternal cross-fostering. LL pups had expanded circulating and splenic immature neutrophils without changes in G-CSF, CXCL2, or splenic *Arntl*. Neutrophil depletion abolished the LL-associated mortality difference.

**Conclusion:** Neonatal mice exhibit time-of-day rhythms in endotoxemic mortality that are phase-distinct from adults, and postnatal constant light exposure amplifies mortality through neutrophil-mediated mechanisms, with implications for NICU light management.

**Impact:**

- Our preclinical data show for the first time that neonatal rodents exhibit a time-of-day variation in their immune response to bacterial toxin
- We show that this variation is distinct from that seen in adult mice.
- We also show that disrupting diurnal light cycling, the primary external circadian cue, at a critical time of immune development alters the immune system’s response to endotoxemia, mediated by an expanded immature neutrophil population.
- This has significant implications given the ubiquitous nature of circadian rhythm disruption in the preterm neonatal population in the NICU and their increased mortality from gram-negative sepsis.

## INTRODUCTION

Circadian rhythm cycles are evolutionarily conserved biological time maintenance mechanisms present in almost every species. They span approximately 24 hours (h) and are synchronized to the 24 h light-and-dark oscillations created by the Earth’s rotational cycle.^1,2^ Light is the primary circadian stimulus, or Zeitgeber (German for “time giver”), which aligns organisms to the external light cycles and anchors them in their geophysical time by setting the diurnal rest-activity cycle.^2,3^ Light stimuli are perceived in mammals by the central master clock – the suprachiasmatic nucleus (SCN) of the hypothalamus – which subsequently entrains multiple peripheral clocks located throughout the body, including those in immune cells. Signals are transmitted from the SCN clock to peripheral clocks through neural and hormonal pathways, synchronizing peripheral tissues to external circadian stimuli.^4,5^ Although peripheral clocks receive synchronization signals from the SCN, cell-autonomous circadian oscillations of molecular processes occur in all peripheral immune cell types, such as macrophages, dendritic cells, lymphocytes, and neutrophils, and these oscillations can persist despite loss or disruption of the input to the SCN.^6,7^ Circadian rhythms are critical regulators of multiple mammalian physiological processes, including the immune response.^8-11^ Disruption of the circadian rhythm leads to immune system dysfunction, with an increased likelihood of tumor development, autoimmune diseases, and exaggerated inflammatory responses.^12^ In adult mice, mortality after *Escherichia coli* lipopolysaccharide (LPS)-induced shock depends on the time of day, with increased cytokine response and mortality at the end of the resting phase compared with the end of the active phase.^13-17^ Constant light exposure also leads to circadian rhythm disruption and upregulates pro-inflammatory genes (*Stat3, Il17ra, Il1a*), amplifies sickness after LPS administration, and increases circulating neutrophil numbers and their ability to release pro-inflammatory cytokines such as IL-1β after LPS injection.^18^

In utero, the fetus grows in an environment with minimal to no external light cues. The fetus is entrained by the maternal circadian rhythm through transplacental transfer of maternal hormones such as melatonin and glucocorticoids, and other neurotransmitters.^19,20^ Radiolabeling studies have visualized the fetal SCN from 18 weeks onward, and non-human primate studies in preterm baboons have shown that the SCN may be light-responsive as early as 24 weeks of gestation.^21-23^ However, the precise timing of the appearance of endogenous circadian rhythmicity and the maturation of the fetal SCN remain unknown. It is currently unknown whether preterm neonates exhibit a diurnal variation in susceptibility to endotoxemia as adult mice do.

Preterm birth is associated with a severe chronobiological disruption as the fetus transitions from a light-dim in utero environment where they are dependent on maternal rhythmic hormonal cues for circadian entrainment, to a highly disruptive, light-intensive neonatal intensive care unit (NICU) environment. Preterm infants born between 24 – 29 weeks gestation do not exhibit any clear circadian patterns until ∼ 32 weeks of postmenstrual age. Physiological rhythmicity does not exist in the neonatal intensive care unit (NICU), and there are multiple external circadian disruptors, such as a lack of day-and-night light schedule, frequent high-decibel noise, including monitor alarms, and multiple interventions throughout the day, all of which contribute to the disruption of the developing circadian rhythm at a time of extreme vulnerability.^24^ Investigational studies in preterm infants rarely take into account the influence of this severe disruption of external circadian cues and loss of fetal and neonatal entrainment, and its impact on short and long-term outcomes. A recent Cochrane review of 20 randomized clinical trials investigating the effects of cycled light vs. continuous light vs. continuous darkness in the NICU found insufficient evidence to support the use of one over the other.^25^

Ten percent of infants in the United States (US) are born prematurely (<37 weeks’ gestational age (GA)), yet 80% of neonatal sepsis-related mortality happens in preterm infants.^26,27^ In addition, although gram-negative sepsis comprises ∼40% of all neonatal sepsis, it accounts for an overwhelming 70% of the cases of neonatal sepsis-related mortality.^26^ *Escherichia coli* (*E. coli*) is the leading gram-negative pathogen in neonates, and prematurity is an independent risk factor for mortality and severe illness in all neonates with *E. coli* sepsis.^26,28^ It is unclear how disruption of external light-dark rhythms associated with preterm birth and subsequent neonatal intensive care unit hospitalization impacts the response of the preterm immune system to bacterial pathogens and contributes to the increased mortality seen in this population. To answer this question, we used a rodent model of early-life circadian disruption from birth, coupled with gram-negative endotoxemia during neonatal life, to show that constant light exposure from birth increases neonatal endotoxemic mortality, driven by an expanded immature neutrophil population.

## METHODS

### Animals

All experimental manipulations were performed on C57Bl/6 mice purchased from Jackson Laboratories, Bar Harbor, ME, USA, and acclimatized to the institutional animal resource center before being set up for breeding. All manipulations were approved by the Institutional Animal Care and Use Committee at Case Western Reserve University School of Medicine, Cleveland, OH, USA.

### Endotoxemia

To induce endotoxemia, pups were administered *Escherichia coli* O55:B5 lipopolysaccharide (LPS, Sigma-Aldrich, USA) at a dose of 5 ug/gm intraperitoneally (i.p.). An equal volume of PBS was injected i.p. for control animals. Pups were monitored every 12 h for moribundity, and mortality was recorded at 24 h and 48 h post-LPS injection. For age-dependent experiments, pups were injected with LPS at P0, P4, P7, P12, P15, P21, and P28 (7 days post-weaning). For all other experiments, unless specified, P4 was used as the experimental endpoint for LPS injections or tissue procurement.

### External circadian cycle disruption model

Breeding pairs were checked daily for the accuracy of the date of birth of neonatal pups. On the day of birth (postnatal day 0, P0), litters with dams were randomized to either standard 12 h light and 12 h dark conditions (LD), with lights on at 6 am (Zeitgeber time 0, ZT0) and off at 6 pm (ZT12), or continuous light conditions (LL), with constant light 24 h/day. ZT0, or Zeitgeber time 0, refers to the time when the external light stimulus starts. For 24 h patterns such as light and dark centered around the Earth’s rotation around the Sun, this resets every 24 h, with ZT24 of the previous time period being the same as ZT0 of the next time period. For the altered light-phase conditions, animals were housed in a light-tight cabinet (Lafayette Instrument Co., USA) with similar temperature and humidity across both arms, which were measured continuously. Light intensity was set at 1500 lux, which is comparable to an overcast, typical Cleveland day. Dams had ad libitum access to food and water, and pups were housed with nursing dams throughout the entire randomization period. Pups were euthanized by isoflurane overdose on P4 for peripheral blood and tissue procurement. Dams that were once housed under altered lighting conditions were not used for further breeding.

For time-of-day experiments to detect diurnal variations in endotoxemic mortality, entire litters housed in LD conditions were injected on P4 with LPS (5 ug/gm) at ZT5 (11 AM), ZT11 (5 PM), ZT16 (10 PM), and ZT23 (5 AM), and followed for mortality and moribundity for 24 hours.

For experiments involving cross-fostering dams between LD and LL litters, timed-pregnant mice were housed in LD conditions, and upon delivery were randomized in pairs to LD or LL conditions with their respective litters. Dams were switched out between LD and LL cages every day at the same time (Fig. S1), and pups were injected with LPS at the same time of day (11 AM) on P4. Pups were housed for 48 more hours in the same conditions to which they had been randomized at birth, and dam crossover continued during this time as well.

### Neutrophil depletion

Neutrophil depletion was performed using the dual-antibody isotype-switch method, originally described by Boivin et al. and modified for neonatal mice by our group.^29,30^ Briefly, we injected P3 pups with 50 µg/gm each of rat anti-mouse Ly6G (1A8 clone, BioXCell, NH, USA) and anti-rat kappa light chain immunoglobulin (BioXCell, NH, USA) 18 h prior to LPS or PBS injection. Depletion of circulating neutrophils was verified in a separate set of experiments (Fig. S2). A repeat dose of dual antibodies was given 4 h post-LPS injection. Pups were followed for mortality every 12 h for 48 h post-LPS. For controls, we injected pups with the same dose of control IgG antibodies on the same schedule as the neutrophil-depletion experiments. We have shown previously that a single dose of the dual-antibody method depletes neutrophils from the peripheral circulation, spleen, and bone marrow significantly better than the standard anti-Ly6G method of neutrophil depletion.^29^

### Peripheral blood collection

Pups were decapitated after deep isoflurane-induced anesthesia, and peripheral blood was collected by inverting the lower part of the animal. Blood was used for red cell lysis immediately after collection (25 seconds in 0.2% hypotonic saline, followed by quenching with an equal volume of 1.6% saline to obtain lysed blood suspension in a final 0.9% isotonic saline solution). The remainder of the collected blood was allowed to coagulate at room temperature for 15 minutes, and then spun down at 1500 relative centrifugal force (rcf) for 10 minutes at 4 °C to obtain serum, which was immediately frozen and stored at −80 °C for future analysis.

### Splenic cell collection

An intact spleen was dissected from animals and crushed using a sterile pestle in 100 μL of PBS. This suspension was passed through a 16G needle several times to obtain a single-cell suspension, then passed through a 70 μm cell strainer. The strained suspension was lysed with 0.2% hypotonic saline for 20 seconds, then quenched with an equal volume of 1.6% saline to obtain a red-cell-lysed splenic cell suspension in 0.9% isotonic saline.

### Extracellular staining and flow cytometry

Lysed blood and splenic cells were spun down at 300 rcf for 10 minutes at 4 °C, and the cell pellet was resuspended in fluorescence-activated cell sorting (FACS) buffer (phosphate-buffered saline + 1% fetal bovine serum + 0.1% 0.5 M EDTA). Cells were stained for viability using the Live/Dead Fixable Yellow Dead Cell stain (Thermofisher, USA) for 20 minutes in the dark at 4 °C, then washed with FACS buffer at 300 rcf for 5 minutes. Cells were then resuspended in 100 μL of FACS buffer and incubated with anti-mouse CD16/32 (BioLegend, USA) for 5 minutes at 4 °C to block the FcR receptors, followed by incubation with conjugated antibodies against immune cell surface markers (Table S1) in the dark for 30 minutes at 4 °C. Cells were evenly split into two vials for myeloid and lymphoid compartments and stained simultaneously. Stained cells were then washed in FACS buffer (300 rcf for 5 minutes), followed by fixation using a 1% paraformaldehyde-based solution (FluoroFix Buffer, BioLegend, USA) for 1 h in the dark at room temperature. Fixed cells were resuspended in 1 mL of FACS buffer and analyzed within 24 h on a BD LSR Fortessa cytometer (CWRU Cytometry Core) using the gating strategies for myeloid and lymphoid compartments as shown in Figures S3 and S4. 50,000 events were counted for peripheral blood samples, and 100,000 events were counted for splenic samples. Cytometer data were analyzed using FlowJo v10 software (BD Biosciences, USA).

### Serum cytokine analysis

Serum was obtained by allowing isolated peripheral blood to coagulate at room temperature for 10-15 minutes, then centrifuging at 1500 rcf for 12 minutes at 4 °C. The supernatant was collected as serum and stored at −80 °C until further analysis. Mouse granulocyte colony-stimulating factor (G-CSF) ELISA kits were purchased from Proteintech, USA, mouse granulocyte monocyte (GM)-CSF ELISA kits from Thermofisher, USA, and mouse CXCL2 ELISA kits were purchased from R&D Biosystems, Inc., USA. 10 μL of serum was diluted 1:5 in the manufacturer-recommended solvents, and ELISA was performed as per the manufacturer’s instructions.

### RNA isolation and quantitative polymerase chain reaction

Single-cell suspensions of red cell-lysed splenic tissue were obtained as described above, spun down, resuspended in RLT Buffer (Qiagen, USA), and stored at −80 °C until RNA extraction. RNA was extracted using the RNeasy Micro Kit (Qiagen, USA) according to the manufacturer’s instructions. cDNA was synthesized from total RNA using QuantiTect Reverse Transcription Kit (Qiagen, USA), followed by quantitative real-time polymerase chain reaction using SYBR Green (BioRad, USA). Gene expression was normalized to *Gapdh* and expressed using the ΔΔCt method. Primer sequences for *Arntl*: Forward–ACCTCGCAGAATGTCACAGGCA, Reverse–CTGAACCATCGACTTCGTAGCG, and Gapdh: Forward–CATCACTGCCACCCAGAAGACTG, Reverse – ATGCCAGTGAGCTTCCCGTTCAG.

### Statistical Analysis

We performed a power analysis (80% power, alpha 0.05) and calculated sample sizes based on baseline mortality data at P4 to detect a 20% difference in mortality. Mortality was represented as Kaplan-Meier curves, and analysis was performed using the log-rank Mantel-Cox test. We used a two-tailed Mann-Whitney test to analyze immune cell subsets across LD and LL circadian conditions, assuming nonparametric distributions. For all statistical analyses, P < 0.05 was considered statistically significant. All experiments were performed on at least 3 separate litters on separate days.

## RESULTS

### Endotoxemic mortality differs by age and time of day in neonatal mice

Neonatal pups were injected with the same weight-based dose of LPS on P1, P4, P7, P12, and P21 (separate litters for each postnatal age) to identify age-dependent differences in mortality after endotoxic shock. 48-hour mortality showed a postnatal age-dependent decrease, with ∼LD50 at P4 (Fig. 1A). Mortality from early-onset gram-negative bacterial sepsis in extremely preterm neonates (22 – 28 weeks GA) has been reported to be between 40 and 50%,^26^ and hence we chose P4 as the experimental endpoint for all subsequent experiments.

**Figure 1:**
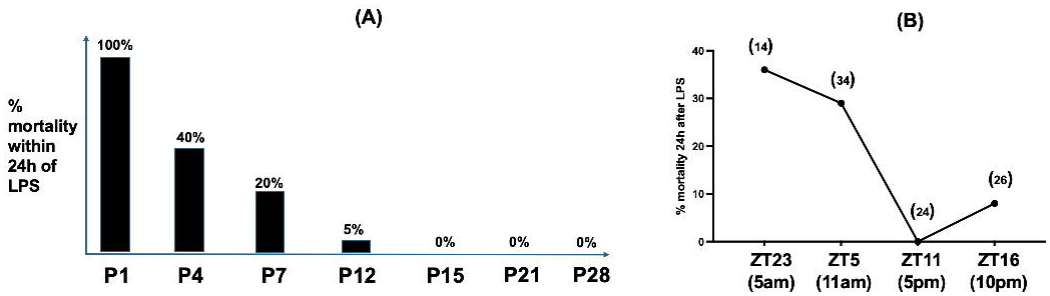
(A) Age-dependent variation in neonatal rodent mortality after intraperitoneal LPS injection. Three separate litters at each postnatal age were injected with LPS (5 ug/gm) and followed for mortality for 24 hours post-injection. Postnatal age has an inverse relationship with endotoxemia-induced mortality, with 100% mortality on P1, 40% at P4, and dropping off sharply after P7. All injections were performed between 9 am and 11 am in pups housed in LD conditions along with their respective dams. (B) Time-of-day-dependent variation in neonatal rodent mortality after i.p. LPS injection (5 ug/gm) on P4 at the times shown in the graph. Mortality was highest when pups were injected at ZT 23 and ZT5, and the lowest when they were injected at ZT11 and ZT16. Numbers in parentheses at each time point correspond to the number of pups injected at that time point.

Diurnal variation in LPS-induced mortality has been extensively characterized in adult rodents.^2,15^ Whether such time-of-day rhythms are already present during the neonatal period, when the SCN development is ongoing and neonatal eyelids are still fused, has not been directly tested. To address this, we injected separate litters of P4 pups housed under standard LD conditions with the same weight-based dose of LPS (5 ug/gm) at four different ZTs spanning the 24 h cycle (ZT5, ZT11, ZT16, and ZT23), and recorded 24 h mortality (Fig. 1B). P4 pups exhibited a clear time-of-day variation in LPS-induced mortality, with higher mortality at ZT23 and ZT5 and lower mortality at ZT11 and ZT16. This pattern, although different from that described in adult C57BL/6 mice,^15^ indicates that diurnal rhythms responsive to endotoxic challenge are established by P4 in mice.

### Disruption of the diurnal variation in external light cycles alters neonatal mortality after endotoxemia

To investigate whether disruption of external light stimuli alters endotoxemic mortality in P4 pups, they were randomized to LD or LL conditions at birth (Fig. 2A) along with their birth dams, followed by induction of endotoxemia with the same weight-based dose of intraperitoneal LPS injections on P4 at the same time of day (11 AM). LD and LL pups did not differ in their weights on P4 (Fig. 2B). Mortality was recorded at 24 h post-LPS and 48 h post-LPS, and during the 48 h post-LPS period, pups were maintained under the same circadian conditions to which they had been randomized at birth, along with their birth dams. Survival after LPS injections was significantly lower in the LL group compared to the LD group, both at 24 h and 48 h post-LPS (Fig. 2C). Mortality was 29% in LD pups at 24 h post-LPS, and increased to 32% at 48 h (n=34). Mortality was significantly higher in LL pups at 73% at 24 h, and remained at 73% at 48 h (n=21). The difference in mortality between LD and LL arms was significant at both 24 h (P=0.0024) and 48 h (P=0.0034) post-LPS (Fig. S5). The odds of mortality within 48 h after LPS in LL vs. LD pups were 5.58 (95% confidence interval 1.71 – 18.18, P=0.006). There was no mortality in any arm at baseline due to housing in altered light conditions. No significant differences existed in mortality between LL and LD conditions for male pups vs. female pups.

**Figure 2:**
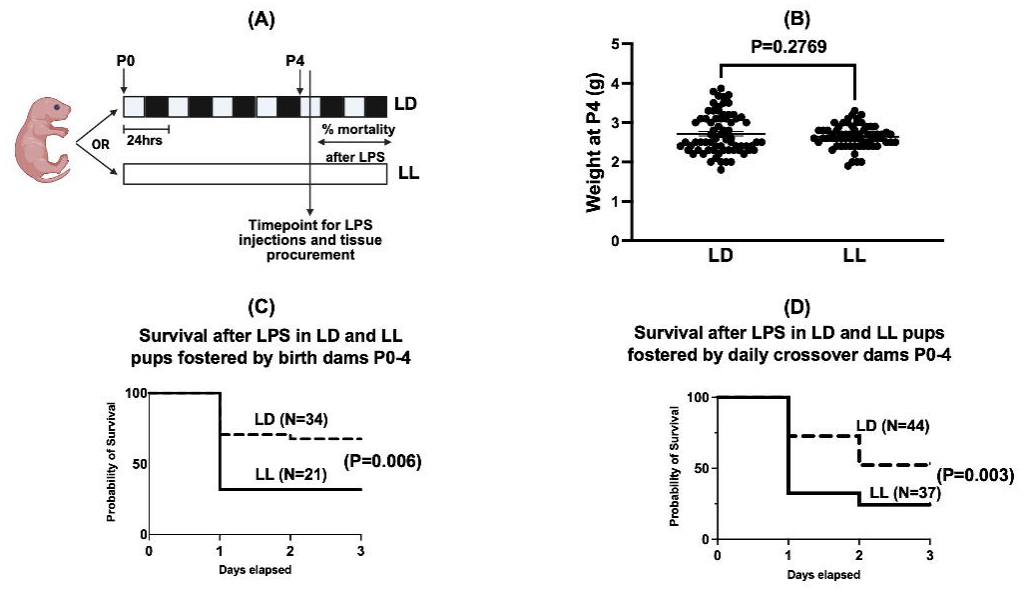
(A) Murine model of early life circadian rhythm disruption. Entire litters were randomly assigned to either constant light exposure throughout the day (LL) or to a standard 12h light and 12 h dark cycle (LD) from birth (postnatal day 0, P0) to P4. For mortality studies, pups were housed under the same conditions to which they had been randomized since birth for 48 h post-LPS injection. (B) Postnatal day 4 weights did not differ significantly between LD and LL pups that were housed with their birth dams. (C) Kaplan-Meier curve of survival 24 h and 48 h after intraperitoneal LPS injection (5 ug/gm) at P4 in LD (N=34, 4 litters) and LL (N=21, 3 litters) pups fostered by birth dams who were also housed in the same external lighting conditions as the pups. At both time points, LL pups had significantly higher mortality compared to LD pups (P=0.006 by log-rank Mantel-Cox test). There was no baseline mortality in either arm from being housed in the circadian cabinet or being randomized to an altered light schedule. (D) Kaplan-Meier curve of survival 24h and 48h after i.p. LPS injection (5 ug/gm) at P4 in LD (N=44, 5 litters) and LL (N=37, 5 litters) pups fostered by dams crossed over between the LL and LD cages every 24 hours at the same time of day throughout the experimental period. At both time points, LL pups had significantly higher mortality compared to LD pups (P=0.003 by log-rank Mantel-Cox test).

To account for litter-to-litter variability, we analyzed mortality with the litter as the unit of analysis using a generalized linear mixed-effects model with the litter as the random intercept for mortality. For 24 h mortality (Fig. 2C), the mixed-effects model yielded an identical odds ratio to the pup-level analysis (Table S2, OR 6.40, 95% confidence interval 1.94 – 21.11, P = 0.002). For the 48 h mortality, the mixed-effects analysis was also consistent with the pup-level analysis (Table S2, OR 6.12, 95% confidence interval 1.46 – 25.68, P = 0.013). As a further sensitivity analysis, we amalgamated the mortality data to per-litter proportions (number of pups who died/total litter size at the time of LPS injections) and applied Welch’s t-test, with the mortality difference being significant at both 24 h (Fig. S6A, P = 0.007) and 48 h (Fig. S6B, P = 0.022) post-LPS.

Litters were housed with dams in the previous experiment, and altered maternal care and changes in the maternal breast milk could change the neonatal immune response. Thus, to separate out the effects of circadian disruption in dams, we carried out separate experiments involving dam crossover between LD and LL conditions with litters maintained in only LD or LL conditions since birth (Fig. S1). Pups with dam crossover also experienced similarly increased mortality upon LPS administration at P4 when housed in LL vs. LD conditions from birth (Fig. 2D). Similar increased mortality was seen in the LL vs. LD pups fostered by daily crossover dams at both the 24 h and 48 h timepoints (Fig. S7), as that seen in pups fostered by their birth dams through the entire experimental period. The odds of mortality within 48 h after LPS in LL vs. LD pups with maternal crossover were 3.41 (95% confidence interval 1.31 – 8.86, P=0.01).

### Constant light exposure from birth alters the circulating and tissue-specific immune profile in neonatal pups

To investigate the cellular basis of the altered immune response to bacterial endotoxin in neonatal pups in altered circadian conditions, we phenotyped the basal immune profile of peripheral blood and spleen of P4 pups randomized to LD and LL conditions from P0 – P4. LL pups have a significantly higher fraction of circulating and splenic neutrophils compared to LD pups (Fig. 3A, 4A). LL pups also had lower monocytes compared to LD pups in their circulation, but this difference did not exist in the splenic compartment (Fig. 3B, 4B). LL pups also had a lower fraction of circulating and splenic NK cells compared to LD pups (Fig. 3C, 4C). There were no differences in B cells, CD4+ T cells, or CD8+ T cells between LL and LD pups, either in the peripheral circulation or in the spleen (Fig. 3D-F, 4D-F). Differences in the circulating and splenic immune cell fractions were similar in male vs. female pups.

**Figure 3.**
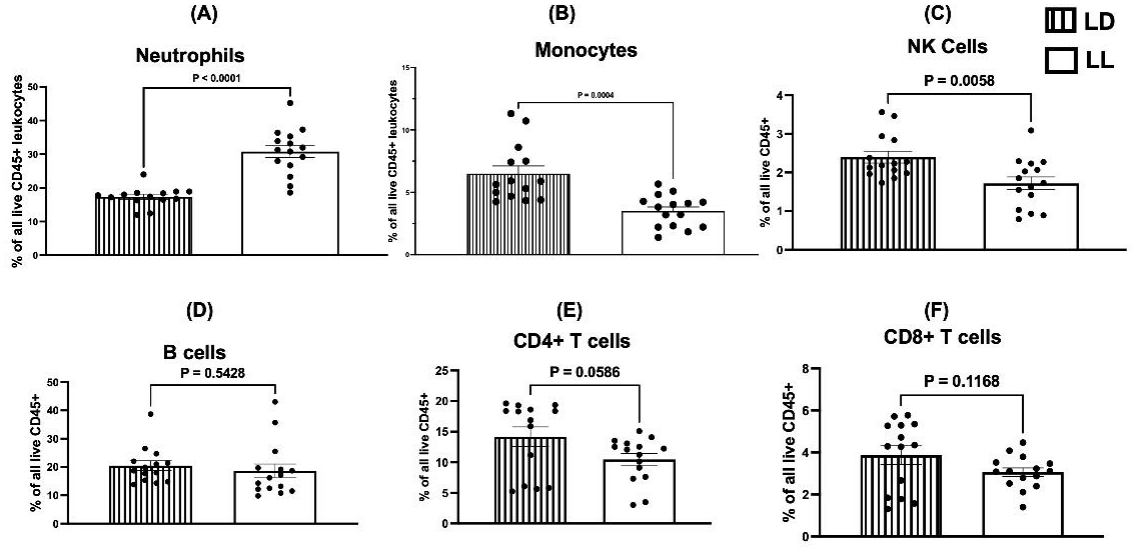
Circulating immune cell populations in peripheral blood isolated from P4 pups housed in LD or LL conditions from P0 – P4, without any exposure to LPS. Lysed whole blood was stained with live/dead stain, followed by extracellular markers as shown in Table S1. (A) Neutrophils (CD45+ Ly6G+ SSC-A^high^) comprised a significantly higher fraction of the live leukocyte population in LL vs. LD pups (P<0.0001), and (B, C) the fractions of monocytes and NK cells were significantly lower in LL vs. LD pups (P=0.0004 and P=0.0058, respectively). (D-F) There were no differences between LL and LD pups in the fraction of B cells, CD4+ T cells, and CD8+ T cells. For all experiments, each data point represents a biological replicate, and pups were randomly chosen from three separate litters for each arm. Data analysis was performed using Mann-Whitney’s test, assuming a non-parametric distribution of the data.

**Figure 4.**
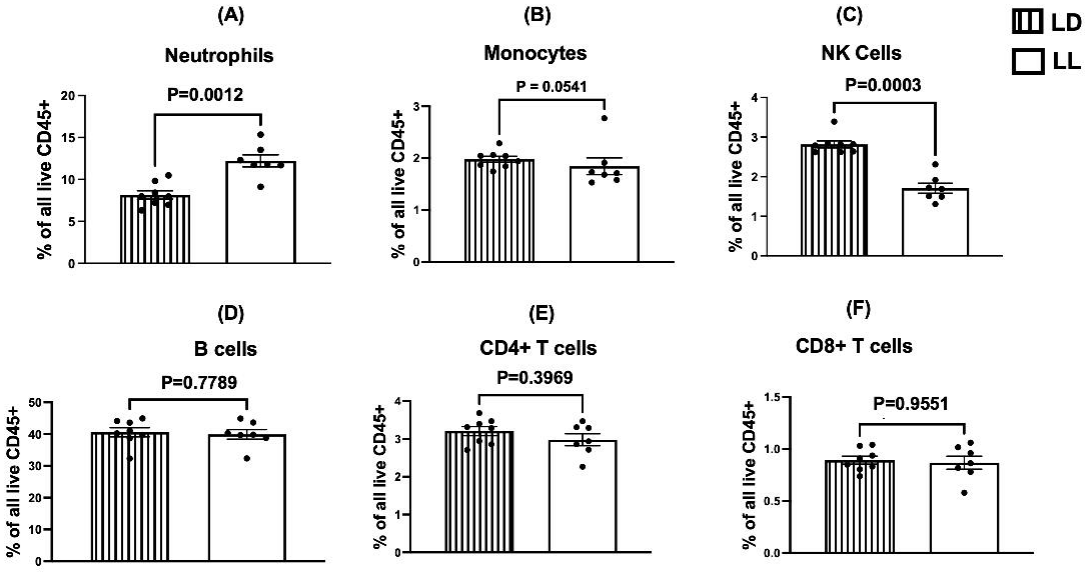
Tissue-specific immune cell populations in spleens isolated from P4 pups randomized to LD or LL conditions from birth to P4, without any exposure to LPS. Crushed and lysed splenic tissue was stained with live/dead stain, followed by extracellular markers as shown in Table S1. (A) Neutrophils (CD45+ Ly6G+ SSC-A^high^) comprised a significantly higher fraction of the live leukocyte population in LL vs. LD spleens (P=0.0012). (B) Unlike peripheral blood, the monocyte fraction did not differ between LD and LL pups. (C) NK cell fraction was significantly lower in LL vs. LD pups (P=0.0003). (D-F) There were no differences between LL and LD pups in the fraction of B cells, CD4+ T cells, and CD8+ T cells in the spleen. For all experiments, each data point represents a biological replicate, and pups were randomly chosen from three separate litters for each arm. Data analysis was performed using Mann-Whitney’s test, assuming a non-parametric distribution of the data.

### Effect of constant light on circulating and splenic immature neutrophils

Within both the circulating and splenic compartments, the immature neutrophil fraction (CD45+ Ly6G+ CD62L^high^) of the total leukocyte population was also significantly higher in LL vs. LD pups (Fig. 5A, B). Because constant light exposure from birth most profoundly affected circulating immature neutrophil and monocyte populations, we measured serum levels of granulocyte CSF (G-CSF) and granulocyte-monocyte CSF (GM-CSF) to investigate whether the altered circulating numbers could be attributable to altered rates of bone marrow production of these myeloid cell populations. G-CSF is known to drive steady-state myelopoiesis.^31^ There was no significant difference between LD and LL G-CSF serum levels at baseline (Fig. 5C). GM-CSF is a cytokine specifically produced by activated T cells, macrophages, and endothelial cells in response to inflammatory stimuli such as endotoxin or pro-inflammatory cytokines such as IL-1, IL-6, and TNF-α, to augment granulocyte and monocyte proliferation and differentiation.^32^ As expected, both LD and LL pups without exposure to any inflammatory stimuli had undetectable baseline serum GM-CSF levels. However, in response to LPS, LL pups have significantly higher serum GM-CSF levels 4 h post-LPS compared to LD pups (Fig. S8). We chose the 4 h time point to avoid survivor bias because it was the earliest time point before any observed mortality in any litter.

**Figure 5.**
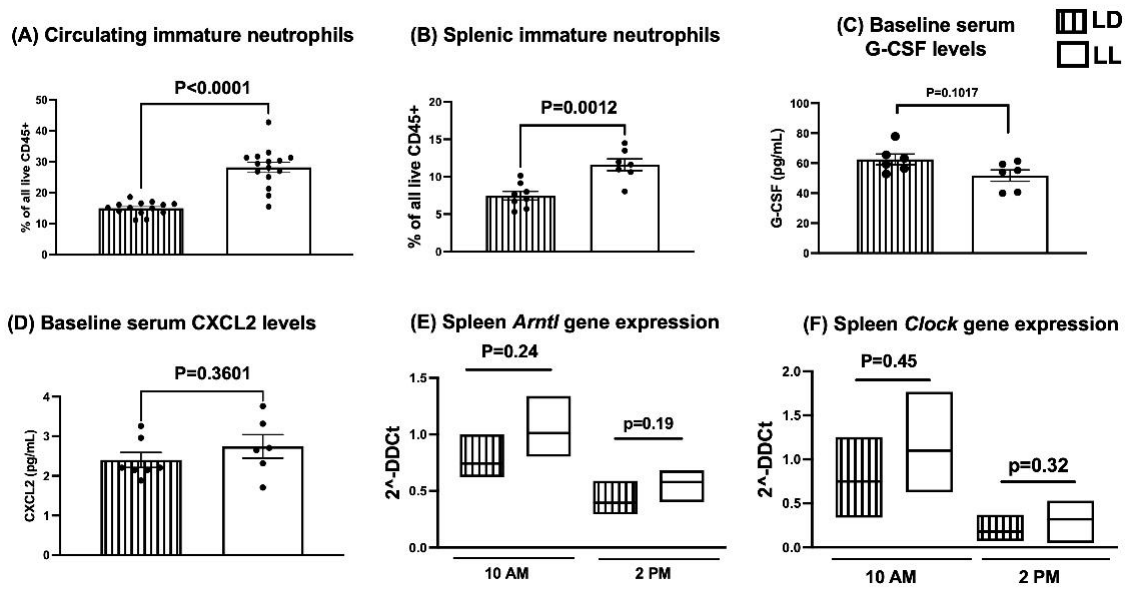
(A, B) Circulating and splenic immature neutrophil fractions out of all live CD45+ leukocytes were significantly higher in LL vs. LD pups at P4 (two-tailed Mann-Whitney t-test). Immature neutrophils were gated as Ly6G+ CD62L^high^ cells after gating for singlets, followed by live cells, followed by CD45+ cells. (C) Serum obtained from untreated P4 pups housed in LD or LL conditions from birth till P4 was used for sandwich ELISA for granulocyte colony-stimulating factor (G-CSF). No significant differences exist in serum G-CSF levels between LD and LL pups. (D) Serum obtained from untreated P4 pups housed in LD or LL conditions from birth till P4 was used for sandwich ELISA for CXCL2. No significant differences existed between LD and LL pups. (E, F) *Arntl* and *Clock* gene expression in total RNA isolated from P4 spleens was not significantly different between LD and LL pups, at either 10 AM (N=4 for LD and N=3 for LL, each animal from a separate litter) or at 2 PM (N=3 for LD and N=5 for LL, each animal from a separate litter).

Decreased BMAL1 expression (encoded by the gene *Arntl*) leads to increased circulating immature neutrophils, mediated by increased CXCL2 levels, the ligand for CXCR2.^33^ Serum CXCL2 levels did not differ at baseline between LD and LL pups (Fig. 5D). As all our tissue procurement for immune cell phenotyping and serum cytokine levels were performed between 10 AM and 2 PM, we investigated total splenic *Arntl* and *Clock* gene expression at both of these time points. There was no statistically significant difference in splenic *Arntl* (Fig. 5E) or *Clock* (Fig. 5F) gene expression between LD and LL pups at either time point. Both *Arntl* and *Clock* expression did decrease from 10 AM to 2 PM, in both circadian conditions, as reported previously.^33^

### Neutrophil depletion decreases mortality in pups exposed to constant light

To investigate the contribution of the increased fraction of circulating and tissue-specific neutrophils to the increased endotoxemic mortality observed in LL vs. LD pups, we depleted P4 pups of neutrophils using our modified dual-antibody technique on P3 (18 h prior to LPS), followed by a repeat dual-antibody dosing 4 h post-LPS. For experimental controls, we injected pups on the same schedule with the same weight-based dose of isotype control IgG antibodies. Neutrophil depletion efficacy in the peripheral circulation was verified in an independent set of experiments (Fig. S2). Isotype control LL pups had significantly higher mortality than isotype control LD pups both at 24h post-LPS (68.8% vs 39.4%, odds ratio 3.38, 95% CI 1.22 – 9.41, P=0.025, Fig. 6A, B, S9A) and 48h post-LPS (68.8% vs. 42.4%, odds ratio 2.99, 95% confidence interval 1.08 – 8.26, P=0.046, Fig. 6A, B, S9B) similar to the mortality trend in pups without any antibody treatments from Fig. 2C. Neutrophil depletion decreased mortality in the LL pups, with the resultant mortality being not significantly different between neutrophil-depleted LL and LD pups, at both 24h post-LPS (30.8% vs 20.8%, odds ratio 1.69, 95% CI 0.46 – 6.14, P=0.53), and at 48h post-LPS (34.6% vs. 33.3%, odds ratio 1.06, 95% CI 0.33 – 3.42, P>0.99, Fig. 6A, B S9). There was no mortality in either the LD or LL arm when depleting or control antibodies were administered alone, without any subsequent LPS injection.

**Figure 6.**
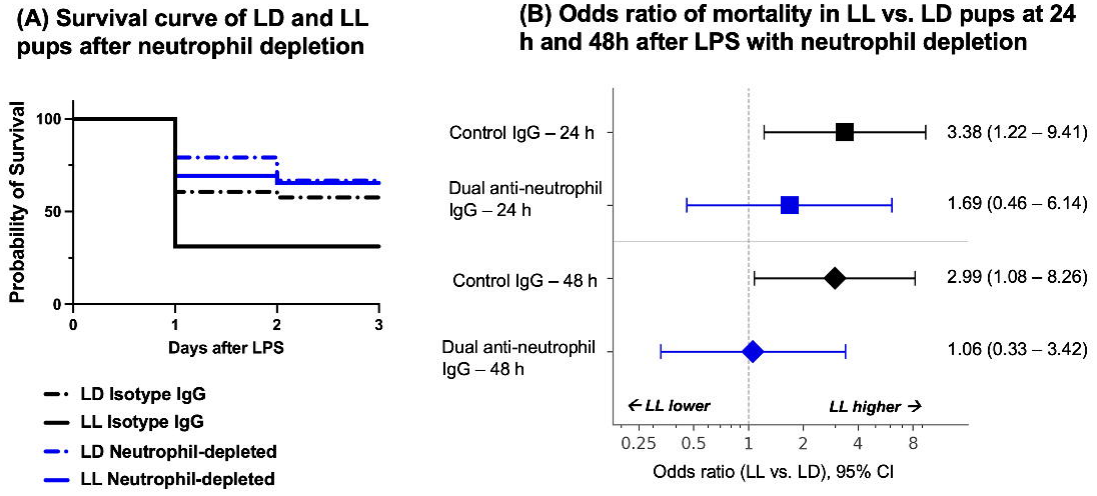
Pups housed in LL or LD conditions were injected intraperitoneally with 50 ug/gm of rat anti-mouse anti-Ly6G (1A8 clone) and 50 ug/gm anti-rat kappa light chain immunoglobulin on P3, 18 h prior to 5 ug/gm LPS injection, followed by a repeat dose of both antibodies 4 h post-LPS to deplete them of neutrophils. For controls, pups received an equal amount of control IgG antibodies and the same dose of LPS on the same schedule. N=33 (4 litters) in LD control IgG arm, N=32 (4 litters) in LL control IgG arm, N=24 (3 litters) in LD neutrophil-depleted arm, and N=22 (3 litters) in LL neutrophil-depleted arm. Mortality was recorded at 24h and 48h post-LPS for both LD and LL arms for both treatments. (A) Kaplan-Meier survival estimates in all 4 groups at 0h, 24 h, and 48 h post-LPS. (B) Forest plot of odds ratios (LL vs LD) for endotoxemic mortality at 24 and 48 hours post-LPS, stratified by anti-Ly6G neutrophil depletion versus IgG isotype control. Squares represent point estimates with 95% confidence intervals, with filled squares being 24 h and filled diamonds being 48 h. The vertical dashed line at OR = 1 represents no effect. Within the IgG isotype control arm, LL pups had significantly higher mortality than LD pups at both time points (24 h OR 3.38, 95% CI 1.22–9.41, P = 0.025, and 48 h OR 2.99, 95% CI 1.08–8.26, P = 0.046, Fisher’s exact test). After neutrophil depletion, the LL vs LD difference was abolished (24 h OR 1.69, 0.46 – 6.14, P = 0.53, and 48 h OR 1.06, 0.33 – 3.42, P > 0.99).

## DISCUSSION

To our knowledge, this is the first direct demonstration of a time-of-day variation in the neonatal rodent response to gram-negative endotoxin challenge, a phenomenon that is well described in adult literature.^15,16^ We show that this diurnal rhythm is at least established by P4, well before neonatal eyelid opening.^34^ This neonatal rhythm is phase-shifted relative to adult rodents, where mortality after LPS challenge peaks at the rest-to-active transition (∼ZT11-12),^15^ and Halberg and colleagues originally described higher daytime (rest-phase) mortality in nocturnal adult mice.^13^ In contrast, our P4 pups exhibited peak mortality at ZT23 (the active-to-rest phase transition) and at ZT5 (mid-rest phase), with the lowest mortality at ZT11, inverse of the adult rhythm. While the biological mechanism of this altered phase dominance in neonatal pups is beyond the scope of this manuscript, several possible explanations exist. Neonatal rodent rhythms are likely entrained by maternal hormonal factors such as glucocorticoids and melatonin transferred through maternal breast milk, and higher maternal glucocorticoids at the onset of the maternal active phase could suppress the neonatal inflammatory response. Second, the neonatal SCN is still maturing and not fully responsive to external circadian cues, and therefore, peripheral clocks and immune rhythms in the neonate may be entrained by ultradian cues such as feeding and maternal contact rather than the 24 h light/dark cycle.^6,7^ Lastly, neonatal corticosterone and melatonin levels might oscillate in different phases as compared to adult rhythms, especially during this critical window of development. We are currently investigating these mechanisms in detail.

We also show that disrupting the normal diurnal variation in the primary Zeitgeber, light, alters the neonatal immune response to endotoxin and that this alteration is independent of the disruption in maternal rhythms caused by housing the dams under altered light conditions. Preterm birth is associated with significant chronobiological disruption of cues that entrain the fetal circadian system, due both to an abrupt cessation of maternal circadian signals and to a lack of a diurnal day-night light cycle in the neonatal ICU.^35,36^ While P4 neonatal pups do not fully recapitulate the preterm human immune system and its response to bacterial antigens, our age-dependent mortality data (Fig. 1A) and prior literature^37^ draw parallels between the rodent immune response at P4 and the preterm neonatal human immune response.

Most information on the timing of fetal and neonatal development and maturation of the suprachiasmatic nucleus and the circadian clock machinery comes from rodent and non-human primate studies.^38,39^ Neurogenesis of the mouse suprachiasmatic nucleus (SCN) occurs during embryonic days (ED) 10 and 15, and is completed by ED16.^39^ Studies involving circadian rhythm disruption in pregnant animals show that the fetal SCN becomes entrained according to the external conditions in which the pregnant mother is housed.^40^ In our model of postnatal circadian rhythm disruption, both the neonatal pup and the pregnant dam get entrained by the altered external lighting conditions. Circadian rhythm disruption in pregnant and in lactating dams has been shown to disrupt the maternal breast milk profile,^41,42^ and alters the postnatal immune response to external antigens. It is likely that LL conditions alter maternal breast milk composition, which could alter the neonatal immune profile and endotoxemic mortality observed in our study. However, the difference in mortality between LD and LL pups persists even after daily maternal crossover, indicating that these effects are intrinsic to the pups, independent of altered maternal care or breast milk composition. Crossover dams also experience circadian rhythm disruption to some extent, as they are not on a strict 12h:12h light: dark schedule, unlike control LD non-crossover dams. However, both LL and LD dams experience a similar degree of circadian disruption in the crossover experiments, while still showing a significant difference in neonatal mortality, lending further credibility to the neonate-intrinsic nature of the immune response under different external light conditions. Additionally, when the non-crossover experiments were re-analyzed using the litter as the primary unit of analysis, the mortality was significantly higher in LL vs. LD litters, demonstrating that the litter as a source of variance in mortality was not significant in our experimental model.

Neonatal mice have the independent ability to be entrained by external light stimuli, even prior to eyelid opening, which occurs around P12.^34^ After birth, external light stimuli are initially perceived by the melanopsin-expressing intrinsically photoactive retinal ganglion cells (ipRGCs), with melanopsin being detected in the retina as early as ED11.5 in mice.^43^ ipRGCs become photosensitive right after birth and can directly sense light and also integrate input from rod and cone photoreceptors and signal via the retinohypothalamic tract, which is also functional on P0 in mice. However, adult-like light response does not occur until P12-14 in mice, when eyelid opening occurs.^44^ Drawing parallels to human development, the SCN is present around 18 weeks and becomes light-responsive around 24 weeks of gestational age (GA), with melanopsin expression starting around GA 9 weeks.^43,45^ Eyelid opening and external light perception start around 28 weeks GA, and therefore our period of disrupted external circadian cues in the murine model corresponds to that of extreme immaturity in human neonates, i.e., between 23 – 28 weeks GA. This is a critical period of development for major biological processes and organ systems, such as the immune system, and disrupting regular circadian entrainment could alter their development and affect long-term mortality and morbidity in this population.

Randomized trials in human preterm neonates have shown that continuous light exposure in the NICU leads to poor weight gain, increased length of stay, unstable heart rate patterns, and decreased nighttime sleep duration in infants, as compared to cycled 12h light/dark phases.^46-50^ There have been no human studies that have investigated the pro-inflammatory potential of continuous light exposure in the NICU. Adult animal studies have shown increased inflammation and pro-inflammatory cytokine production in response to LPS at the end of the resting phase in adult mice housed in standard 12 h light: 12 h dark conditions, compared to that at the end of the active phase.^13^ Expression of the core circadian gene, *Arntl*, which encodes for the protein, BMAL1, decreases at the end of the active phase and is highest at the end of the active phase.^51^ Myeloid-BMAL1 has been shown to be anti-inflammatory, and adult mice lacking myeloid-BMAL1 exhibit a pro-inflammatory phenotype and increased endotoxemic mortality compared to their control counterparts. Myeloid-BMAL1 knockout mice also experience a loss of diurnal rhythmicity in endotoxemic mortality, with sustained high levels of mortality at the end of both light and dark phases. It is possible that chronic exposure to constant light from birth induces a downregulation in BMAL1 expression in LL pups, specifically in the neutrophil compartment, leading to exaggerated mortality after LPS exposure, similar to that seen in adult myeloid-BMAL1 knockout mice.

Our observation that the two core circadian genes, *Clock* and *Arntl*, both oscillate similarly in LD and LL conditions (at least between 10 AM and 2 PM) in neonatal spleens points towards the autonomous nature of peripheral clock gene oscillations, independent of external circadian conditions.^52^ Cell-intrinsic clocks control immune cell trafficking, recognition of external antigens, cytokine production, and immune cell effector function, and disruption of peripheral clocks alone, independent of SCN control, can alter host immune response to infectious challenges.^53,54^

The expansion of CD62L^high^ immature neutrophils in LL pups in our model initially suggested involvement of the BMAL1–CXCL2 axis, which Adrover and colleagues established as the principal regulator of diurnal neutrophil aging in adult mice.^33^ In their model, neutrophil-intrinsic BMAL1 drives diurnal variation in CXCL2 production, which acts in an autocrine manner through CXCR2 to promote the transition from an immature CD62L^high^ to an aged CD62L^low^ phenotype as the light phase progresses, with a CD62L^high^ neutrophil population during the light phase and a CD62L^low^ neutrophil population during the dark phase. Neutrophil-specific *Arntl* (BMAL1) deletion abrogates this diurnal variation in immature and aged circulating neutrophils, leading to a persistently increased population of immature CD62L^high^ neutrophils at all times of day. Our data, however, do not support this axis as the driver of the LL phenotype of increased CD62L^high^ neutrophils. Since splenic *Arntl* and *Clock* expression declined comparably in both P4 LD and LL pups from ZT4 to ZT8, and serum CXCL2 levels were similar between the two groups at baseline, this indicates that early-life constant light expands the immature neutrophil population through a mechanism distinct from the adult BMAL1–CXCL2 pathway. We acknowledge, though, that neutrophil trafficking was not investigated in our study and there could still be a difference in neutrophil trafficking or egress from the bone marrow in LL vs. LD conditions.

It is unclear from our studies, though, whether the lack of difference between *Arntl* and *Clock* gene expression changes in LD and LL pups is simply due to the intact rhythmicity of these genes in the peripheral tissues autonomous of external light conditions, or due to a lack of perception of light or SCN immaturity at this age and thereby an inability to synchronize the peripheral clocks to the external conditions. Additionally, *Arntl* and *Clock* gene expression was measured in bulk splenic RNA, which can dilute cell-specific rhythms. *Arntl* oscillates in opposite phases between splenic macrophages and dendritic cells in adult mice, with *Arntl* expression increasing from ZT4 to ZT12 in macrophages and decreasing from ZT4 to ZT12 in dendritic cells.^55^ A neutrophil-specific change could therefore still be contributory and not have been detected in bulk splenic PCR. A definitive answer will require investigation of diurnal variation in the neutrophil-specific transcriptome in our neonatal model, which is the focus of our ongoing work.

The basal neutrophil population is significantly higher in both circulating and splenic compartments in LL vs. LD pups. Steady-state myelopoiesis and the differentiation and mobilization of granulocytes (neutrophils and eosinophils) are driven by G-CSF. Our finding that G-CSF levels do not differ between LL and LD pups indicates that the increased neutrophil fraction observed in LL pups is not due to increased bone marrow production. Possible explanations include decreased neutrophil margination to the endothelium or increased neutrophil egress from the bone marrow to the peripheral circulation.

The observation that neutrophil depletion using our dual antibody technique results in significantly decreased endotoxemic mortality in both LL and LD pups, with no residual difference between LL and LD mortality, demonstrates the critical role of the neutrophil population in endotoxemic mortality in the neonatal population, and in the exaggerated mortality seen after constant light exposure from birth. Neutrophils are a double-edged sword in infectious and inflammatory states. They are necessary for clearance of bacterial antigens, but they also release pro-inflammatory cytokines and proteases, resulting in a cytokine storm, tissue damage, vascular injury, and metabolic acidosis, which can progress to multi-organ failure and death.^56^ It is unclear from our studies whether the increased mortality that we attribute to the neutrophil population is due to the observed increased fraction of circulating neutrophils or whether these neutrophils have an increased ability to induce endotoxic damage, such as increased cytokine production, production of neutrophil extracellular traps, or production of reactive oxygen species.^57^ GM-CSF levels, which did not differ at baseline between LD and LL pups, were higher in LL pups after LPS. GM-CSF drives emergency myelopoiesis and is known to decrease neutrophil migration, decrease neutrophil apoptosis, increase neutrophil granule release, and increase neutrophil ROS production, all of which could contribute to the increased neutrophil population and the neutrophil-driven mortality observed in LL pups.^58^ It is also possible that GM-CSF is a marker of the severity of the pro-inflammatory response in LL pups and not a direct contributor to it. A very elegantly conducted study showed that in human subjects, GM-CSF levels in response to ex vivo LPS stimulation are controlled by an intrinsic endogenous circadian clock, peaking within an hour of the onset of the dark phase.^59^ Future studies will focus on functional testing of LL vs. LD neutrophils to characterize their inflammatory potential, and on GM-CSF blockade experiments to investigate the contribution of GM-CSF to the lethal phenotype observed in LL pups.

Our studies have several technical and translational limitations. Mice are nocturnal animals, so their active phase occurs during the dark phase of the 24 h circadian period. Hence, the translational relevance of this study to human neonates is unclear at this point. However, the effects of circadian disruption are largely evolutionarily conserved,^60^ and this study aimed to disrupt external circadian cues and investigate their effect on the neonatal immune response. Preterm neonates in the NICU experience significant disruptions in their circadian rhythms, but the amount and duration of light exposure and the degree of variation in the diurnal cycle in the NICU have not been quantified previously. In addition, dams are housed with the pups in altered light conditions throughout the entirety of the randomization period. Due to the nature of our model, it is not possible to separate pups from lactating dams during the randomization period. Although our dam crossover experiments demonstrate the neonate-intrinsic nature of the change in mortality in LL vs. LD conditions, there is likely still a contribution of altered maternal care and breast milk metabolic profile which is contributing to the higher neonatal LL mortality. Maternal circadian rhythm disruption prior to delivery has been shown to alter the neonatal immune response and gut microbiota, increasing susceptibility to neonatal necrotizing enterocolitis.^42^ However, as previously mentioned, there are several key differences between this and our study, including but not limited to the prenatal vs. postnatal timing of circadian disruption and the model of circadian disruption, lending novelty to this current study. We are currently investigating changes in maternal breast milk composition and infant gut microbiota in our model of circadian rhythm disruption. Although we performed a comprehensive profiling of the basal circulating and splenic immune cell profile, we lack data on the immune profile post-LPS. Immune cells migrate to the site of inflammation/injury, which is the peritoneum in this case. Sampling of the peritoneal fluid in P4 murine pups is technically challenging, yields inaccurate results, and has therefore been avoided in our study. We also acknowledge that LPS does not truly recapitulate Gram-negative sepsis, and studies investigating the effects of early-life circadian rhythm disruption in live bacterial sepsis are ongoing in our laboratory. While we did not detect any sex-specific differences in the mortality or the immune cell repertoire between LL and LD pups, our studies were not powered to detect sex differences. Additionally, we do not yet know the long-term implications of early-life circadian rhythm disruption and its effects on the immune profile, which will be investigated in future studies.

## Data Availability Statement

No datasets were generated or analyzed during the current study.

## AUTHOR CONTRIBUTIONS

DM, AT, CI, and LN conceived and planned the experimental design and the presented idea.

DM, SC, KW, SK, and CI performed all experimental methodologies, interpreted data, and performed statistical analysis on all experimental data in the manuscript.

DM, SC, KW, AT, SK, CI, PM, and LN contributed to the writing, editing, and critical analysis of the manuscript.

DM and LN directed the entire project and provided funding support.

## CONSENT STATEMENT

No human subject research was conducted and hence consent was not required as part of this study.

