## Supplementary tables and figures for "Diurnal variation in neonatal endotoxemic mortality and the effects of early-life circadian disruption"

**TABLE S1: Fluorophore-conjugated antibodies used for immune cell gating:**

| Surface marker | Detected Emission in nm (Laser) | Source | Identifier |
| --- | --- | --- | --- |
| Live/Dead Stain | 525 (violet) | Invitrogen | L34959 |
| CD45 | 670 (red) | Biolegend | 103112 |
| CD11b | 780 (green) | Biolegend | 101215 |
| Ly6C | 440 (violet) | Biolegend | 128031 |
| Ly6G | 515 (blue) | eBioscience | 11966882 |
| CD3 | 515 (blue) | Biolegend | 100203 |
| CD4 | 575 (green) | Biolegend | 100407 |
| CD8 | 780 (red) | Biolegend | 140421 |
| CD19 | 440 (violet) | Biolegend | 152421 |
| NK1.1 | 780 (green) | Biolegend | 156513 |

**TABLE S2: Mortality after LPS in LD vs. LL pups with survival analysis using pup and using the litter as the unit of analysis:**

| Analysis type and unit of analysis | Mortality difference at 24 h | Mortality difference at 48 h |
| --- | --- | --- |
| Fisher’s exact test using pup as unit of analysis | OR 6.4 (95% CI 1.94 – 21.11, P = 0.002) | OR 5.58 (95% CI 1.71 – 18.18, P = 0.006) |
| Mixed effects analysis using litter as random intercept | OR 6.4 (95% CI 1.94 – 21.11, P = 0.002) | OR 6.12 (95% CI 1.46 – 25.68, P = 0.013) |
| Welch’s t test using litter as a unit of analysis with mortality proportions | P = 0.007 | P = 0.022 |

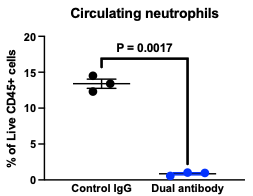

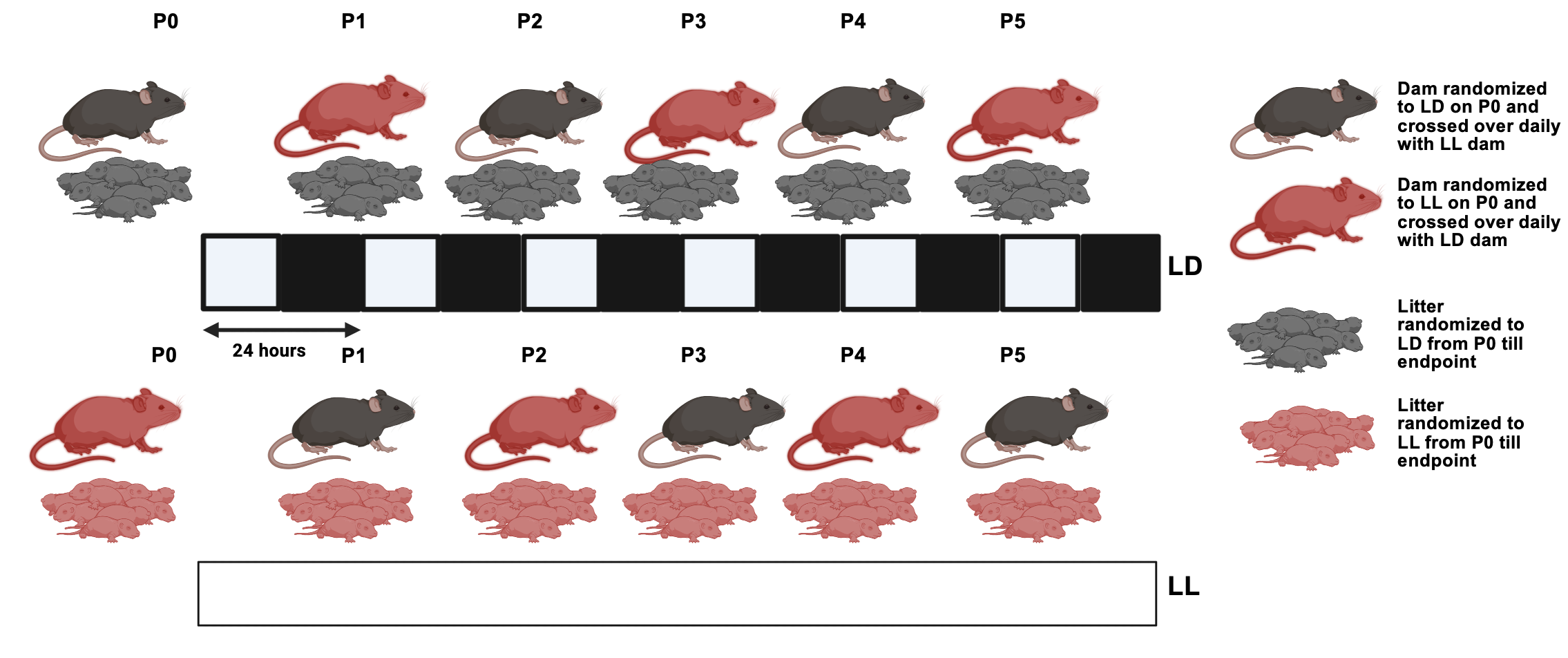
**Fig. S1. Maternal crossover fostering experimental design.** Timed-pregnant breeding pairs were set up to ensure both LD and LL litters had the same date of birth. Dams and their respective litters were randomized together to either LD or LL conditions at birth. While litters stayed in the same cage throughout the experimental period, dams were switched between LD and LL cages every day at 5 pm until the end of the experimental period. Dams were always switched between the same set of cages, so that every other day they would return to their birth litter. Although some cannibalization occurred in this experimental design, LPS injections were carried out only in litters with <10% cannibalization.

**Fig. S2. Verification of circulating neutrophil depletion** after the dual-antibody isotype-switch method compared to control IgG administration. P3 pups received 50ug/gm each of rat anti-mouse Ly6G (1A8 clone, BioXCell, NH, USA) and anti-rat kappa light chain Ig (BioXCell, NH, USA) 18 h prior to blood collection. Control pups received the same amount of isotype control IgGs on the same schedule. Peripheral blood was lysed for red cells, followed by staining for intracellular and extracellular Ly6G. Neutrophils were defined as cells positive for either intra- or extracellular Ly6G (or both), and their number was expressed as a fraction of live CD45+ cells. Dual antibody pups had significantly lower percentage of neutrophils in their peripheral blood as compared to control IgG pups (P = 0.0017, Welch’s t-test).

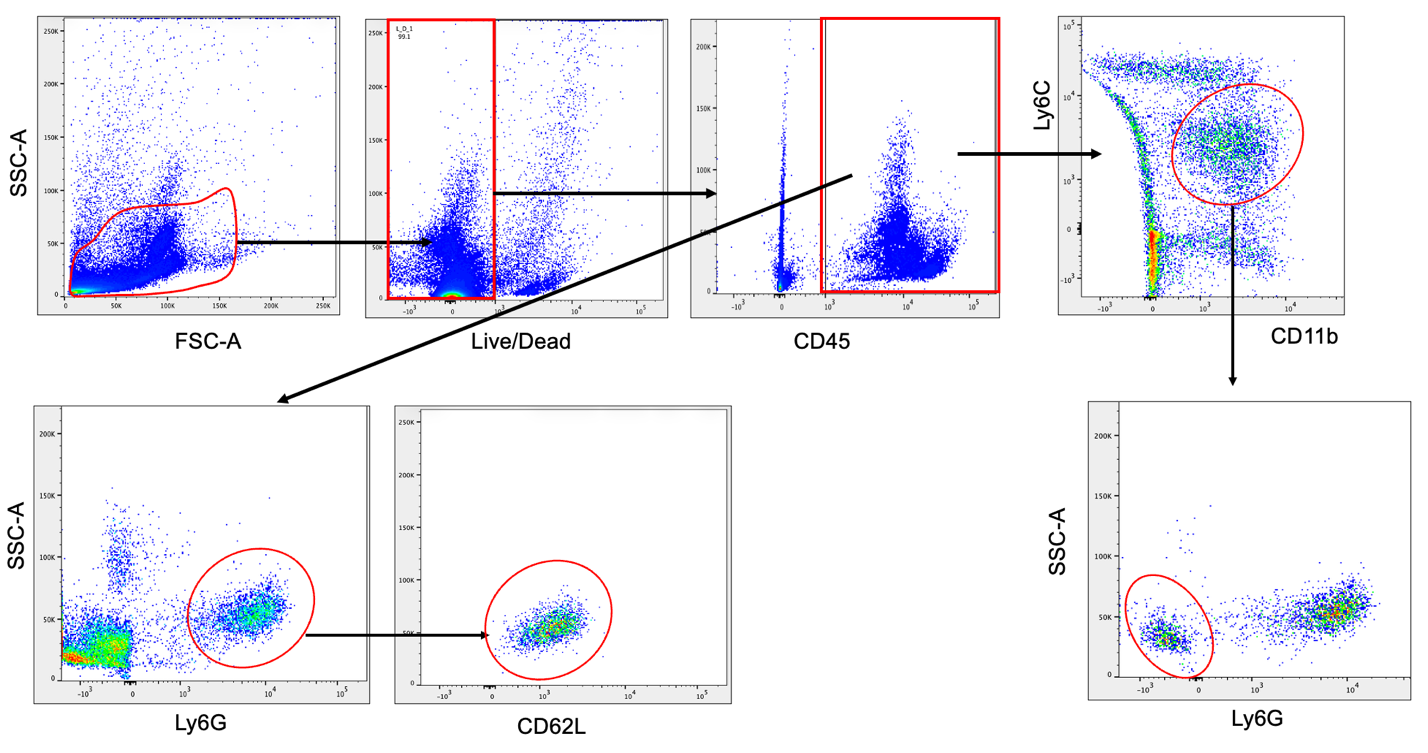
**Fig. S3. Gating strategy for myeloid populations** on the BD LSR Fortessa cytometer using antibodies and detection lasers listed in Table S1. Unless otherwise labeled, the left y-axis indicates side scatter-area (SSC-A). Initial cell populations of appropriate size and granularity based on SSC-A and forward scatter-area (FSC-A) were gated for live cells, followed by leukocytes (CD45+). CD45+ cells were gated for Ly6G to identify neutrophil populations, which were then gated for CD62L to identify immature neutrophils. CD45+ leukocytes were also gated for CD11b+ Ly6C+ SSC-A^low^ Ly6G- to identify the monocyte population.

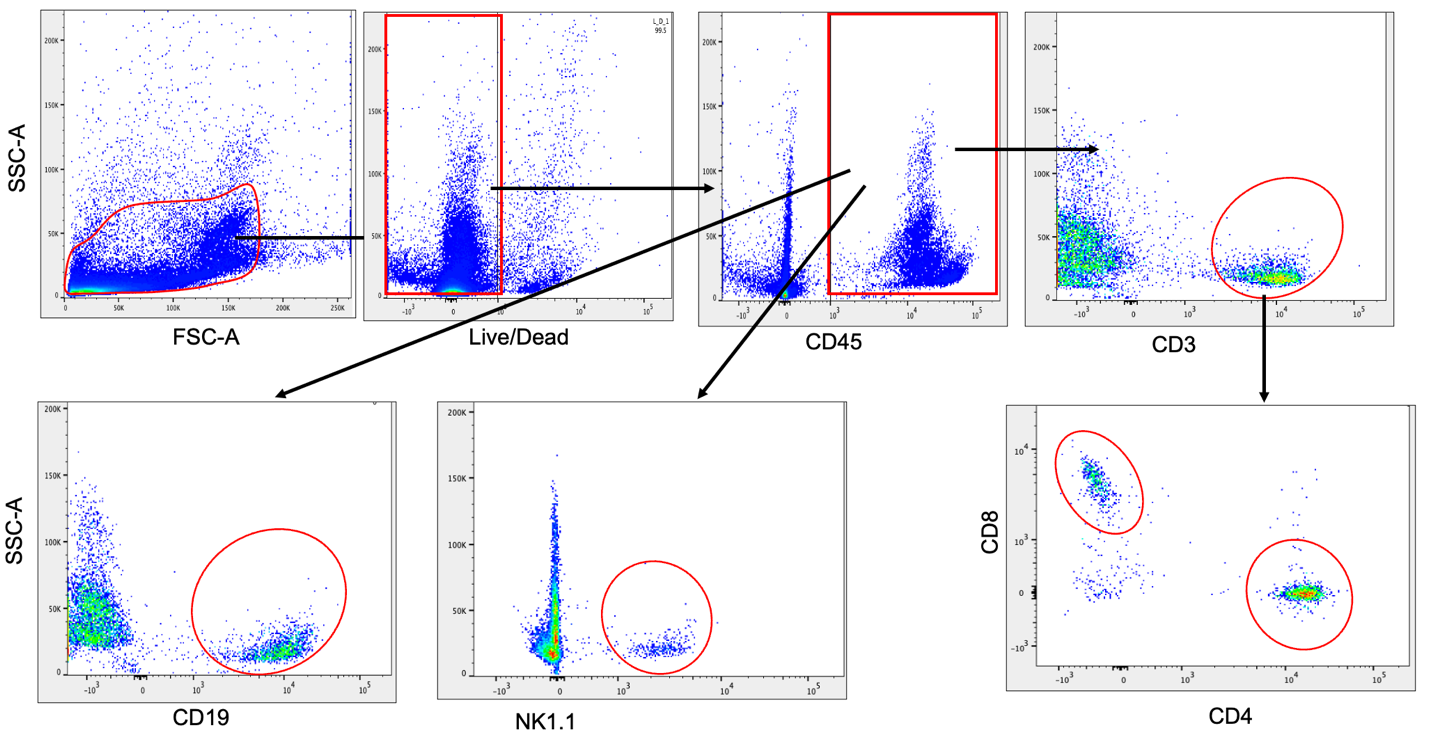

**Fig. S4. Gating strategy for lymphoid populations** on the BD LSR Fortessa cytometer using antibodies and detection lasers listed in Table S1. Unless otherwise labeled, the left y-axis indicates side scatter-area (SSC-A). Initial cell populations of appropriate size and granularity based on SSC-A and forward scatter-area (FSC-A) were gated for live cells, followed by leukocytes (CD45+). CD45+ cells were gated for CD3 to identify T cell populations, which were then gated for CD4 and CD8 to identify CD4+ T cells and CD8+ T cells, respectively. CD45+ leukocytes were also gated for CD19 to identify B cells and NK1.1 to identify NK cells.

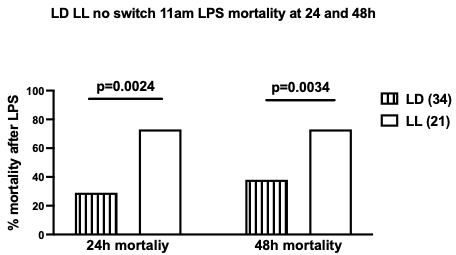

**73%**

**73%**

**32%**

**29%**

**Fig. S5. Mortality 24 h and 48 h after intraperitoneal LPS injection** (5ug/gm) at P4 in LD (N=34, 4 litters) and LL (N=21, 3 litters) pups, fostered from birth by their birth dams housed in the same lighting conditions as the pups. At both time points, LL pups had significantly higher mortality compared to LD pups – 73% vs. 29% at 24 h (p=0.0024) and 73% vs. 32% at 48 h (p=0.0034), by two-sided Chi-square test. There was no baseline mortality in either arm from being housed in the circadian cabinet or being randomized to an altered light schedule.

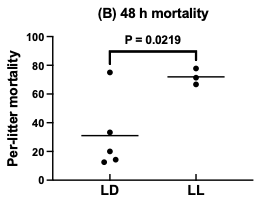

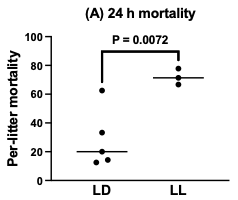

**Fig. S6. Mortality differences between LL and LD pups with litter as the unit of analysis**. Each symbol represents the mortality rate (number of pups that died divided by litter size) for an individual litter. At 24 h, LL per-litter mortality (mean 72.0%) was significantly higher than LD (mean 28.5%; Welch's t-test P = 0.007). At 48 h, LL mortality (mean 72.0%) remained significantly higher than LD (mean 31.0%, Welch's t-test P = 0.022).

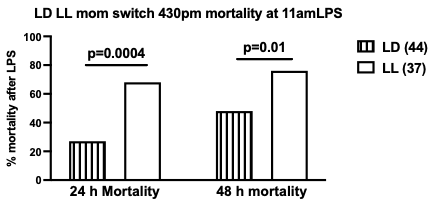

**76%**

**68%**

**48%**

**27%**

**Fig. S7. Mortality 24 h and 48 h after intraperitoneal LPS injection in cross-fostering experiments.** LPS (5ug/gm) was injected at P4 in LD (N=44, 5 litters) and LL (N=37, 5 litters) pups, fostered by dams that were crossed over between the LL and LD cages every day at the same time, as depicted in Fig. S1. At both time points, LL pups had significantly higher mortality compared to LD pups – 68% vs. 27% at 24 h (p=0.0004) and 76% vs. 48% at 48 h (p=0.01), by two-sided Chi-square test.

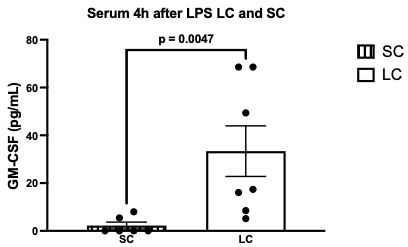

**LL**

**LD**

**Figure S8. Serum GM-CSF levels** 4h after injection of 5ug/gm of intraperitoneal LPS into P4 pups. LD = standard lighting conditions, LL = constant light exposure from birth.

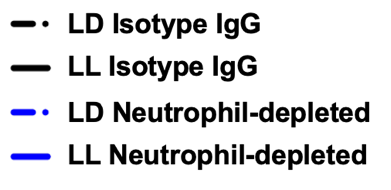

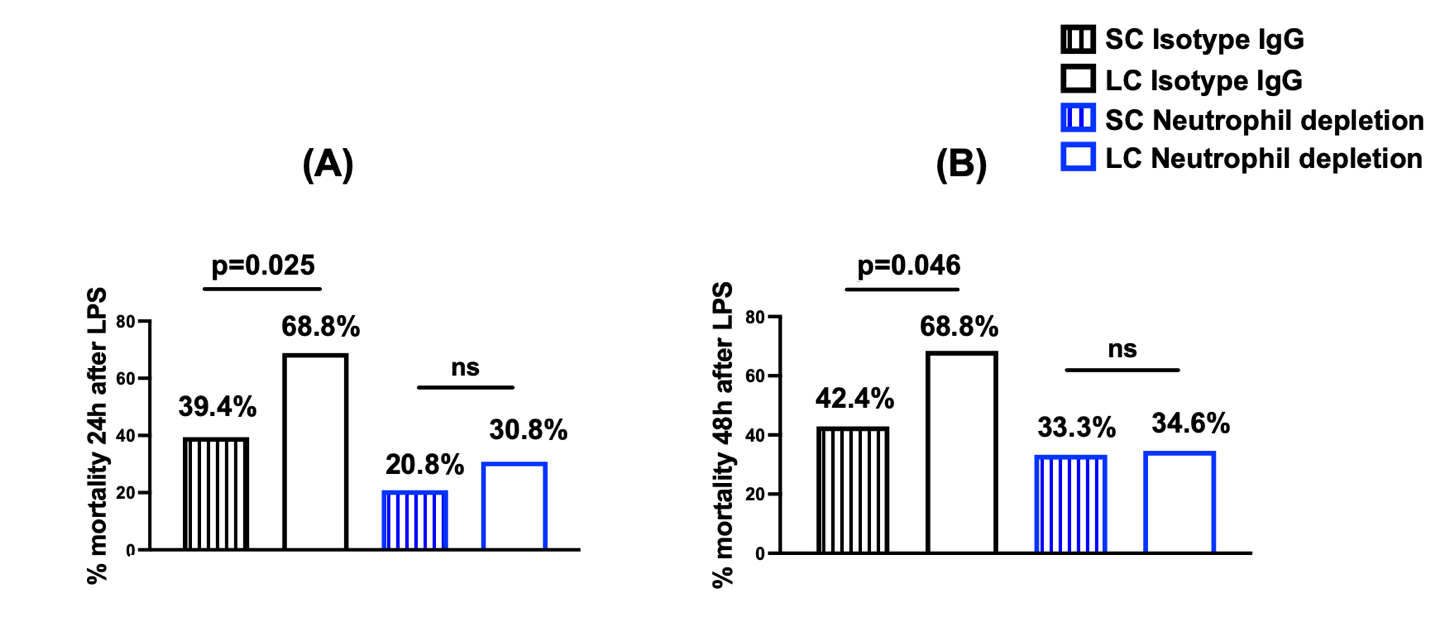

**Figure S9. Mortality in LD and LL pups after neutrophil depletion.** Pups housed in LL or LD conditions were injected intraperitoneally with 50ug/gm of rat anti-mouse anti-Ly6G (1A8 clone) and 50ug/gm anti-rat kappa light chain immunoglobulin on P3, 18 h prior to 5ug/gm LPS injection, followed by a repeat dose of both antibodies 4 h post-LPS to deplete them of neutrophils. For controls, pups received an equal amount of control IgGs and the same dose of LPS on the same schedule. N=33 (4 litters) in LD control IgG arm, N=32 (4 litters) in LL control IgG arm, N=24 (3 litters) in LD neutrophil-depleted arm, and N=22 (3 litters) in LL neutrophil-depleted arm. Mortality was recorded at (A) 24 h and (B) 48 h post-LPS for both LD and LL arms for both treatments. Similar to pups without any antibody treatments, LL pups treated with control IgG had higher 24 h (68.8% vs. 39.4%, p=0.009) and 48 h (68.8% vs. 42.4%, p=0.016) mortality compared to the LD arm. After neutrophil depletion, mortality did not differ significantly between LL and LD pups at either 24 h (30.8% vs. 20.8%) or 48 h (34.6% vs. 33.3%) post-LPS.
